# Standardized Electrophysiological Recording of Brain Organoids with a High-Density Microelectrode Array System

**DOI:** 10.64898/2026.12.03.771025

**Authors:** David Smeele, Sonia Cerchio, Gemma Gomez-Giro, Chiara Magliaro, Jens C. Schwamborn

## Abstract

Brain organoids provide powerful models to study human neural development and disease. Here, we present a standardized method for recording the electrophysiological activity from cerebral and cortical organoids using a high-density microelectrode array platform. The protocol details organoid generation, plating procedure, recording parameters, and data analysis workflows to ensure reproducibility and high signal quality. We demonstrate reliable detection of spontaneous network activity, enabling functional characterization and longitudinal studies of organoid maturation and neurophysiological phenotypes across experimental conditions and platforms.

**Graphical abstract:** 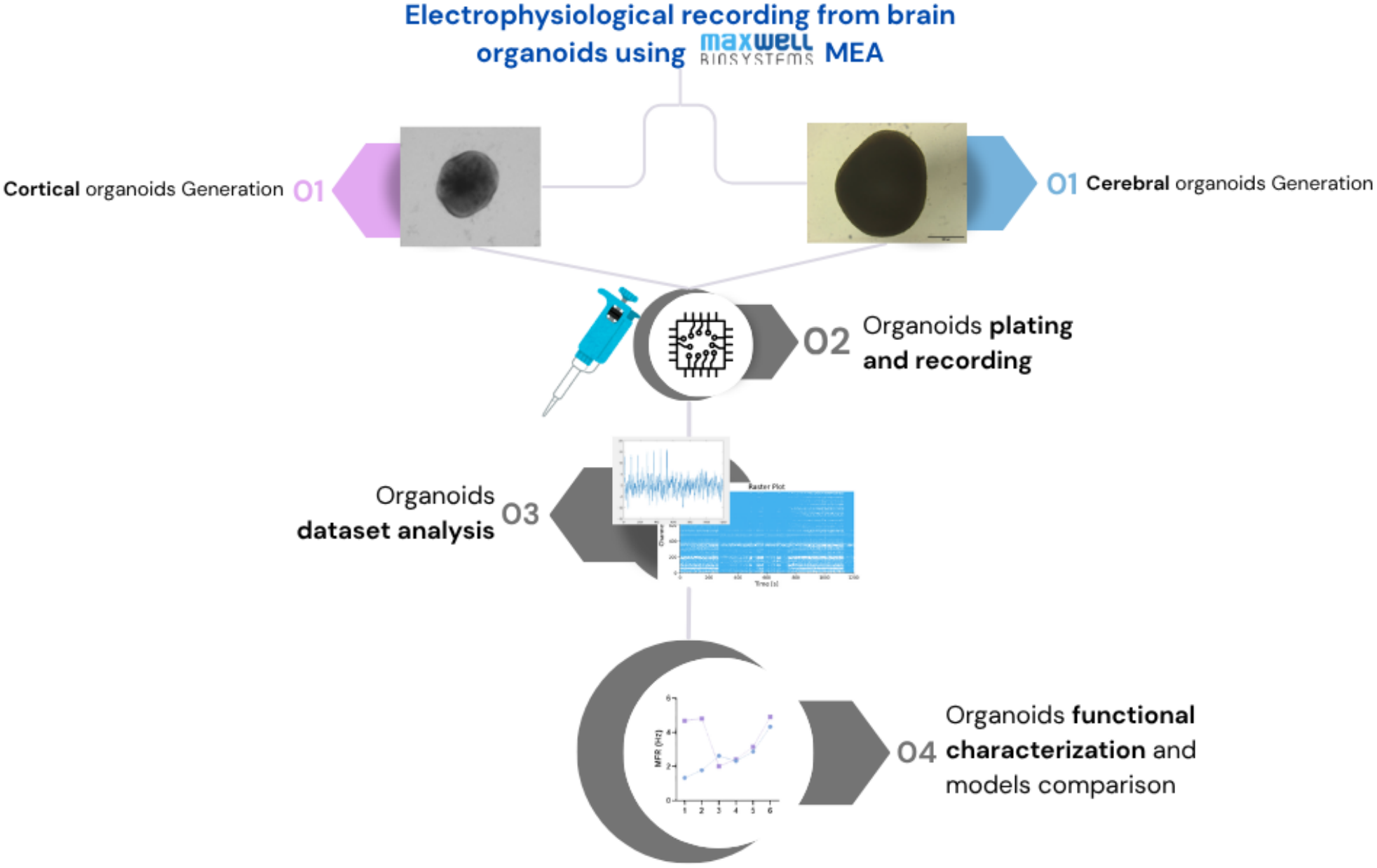

## Before you begin

The protocol below describes the steps for generation, plating, and recording of two different cellular models: cerebral organoids and cortical organoids. For complete details on the protocols used for their generation, please refer to Lancaster et al., 2013[1] and Velasco et al., 2019[2]. All cell lines used are listed in the key resources table of this protocol.

Brain organoids have revolutionized neuroscience by offering unprecedented *in vitro* models of human brain development. Lancaster’s unguided cerebral organoid protocol generates self-organizing structures that recapitulate multiple brain regions, making them ideal for studying broad developmental processes and disorders like microcephaly [3]. Velasco’s guided cortical organoid protocol, by contrast, produces more reproducible, homogeneous dorsal forebrain tissue with consistent cellular composition, reducing batch-to-batch variability – a major limitation of the Lancaster approach. Among the key advantages of both systems are their human-specific genetic background, their capacity to model complex diseases, and their potential to bridge the translational gap between rodent models and clinical outcomes. They also serve as platforms for drug screening and personalized medicine when derived from patient iPSCs – as in this specific study. However, significant limitations persist: organoids lack vascularization, leading to necrotic cores in larger structures, and they remain immature compared to *in vivo* fetal tissue, often stalling at second-trimester equivalents [4]. The absence of non-neural cell types limits their physiological relevance. Reproducibility and standardization remain ongoing challenges, particularly for the Lancaster protocol. Protocols for cortical organoids are abundant [5–7] but remain low throughput. Ethical concerns surrounding the potential emergence of sentience or pain perception in increasingly sophisticated organoids have also intensified as the field advances [8]. Despite these hurdles, iterative improvements continue to push organoid technology toward greater biological fidelity.

Electrophysiological recordings have been performed with the Maxwell MaxTwo (https://www.mxwbio.com/products/maxtwo), equipped with MaxTwo 24-well and 6-well plates (https://www.mxwbio.com/products/maxtwo#Plate-Specifications).

The MaxTwo by MaxWell Biosystems is an advanced multi-well high-density microelectrode array (HD-MEA) platform designed for high-resolution, non-invasive electrophysiological recording and stimulation of active cells, such as iPSC-derived neurons, brain slices, and organoids. By packing 26,400 microelectrodes into each well, the system allows researchers to monitor electrical activity across multiple spatial scales, from subcellular features and single action potentials up to complex neural networks, in parallel. It is worth to highlight, however, that recording a spheric object with a planar electrode array- as in this case – an important part of the data is lost despite the sensitivity of the electrodes.

### Pros

- **Unmatched Spatial Resolution:** the high electrode density (3265 electrodes/mm^2^ - https://www.mxwbio.com/products/maxtwo) enables precise tracking of single-cell action potentials and subcellular dynamics. As a comparison, other MEA systems are Axion CytoView MEA with 11 electrodes/mm^2^ and MultiChannel Systems, with 4225 electrodes/mm^2^.
- **High Throughput:** multi-well formats (24-well plates) enable parallelized drug screening, disease modeling, and phenotype comparisons across multiple samples at once.
- **User-Friendly:** the system is easy to use and is equipped with an intuitive, user-friendly interface.
- **Targeted recording:** By selecting the most active electrodes for recording the user obtains a very high temporal resolution.
- **Rich data:** With the high frequency recordings of the targeted electrodes spikes, waveforms, signal propagation and local field potentials can be extracted and analyzed.
- **Low noise:** The sensitivity of the electrodes (CMOS array) together with the high density causes the noise to be very low.
- **API:** Measurement configurations, stimulation paradigms, closed-loop pipelines, and analysis can be performed with the API allowing the code to directly control the hardware.

### Cons

- **Massive Data Overhead:** the high frequency rate of the acquisition (10 kHz/channel) generated across thousands of channels requires robust computing power, significant storage infrastructure, and dedicated analytical pipelines (generating around 20 GB of raw data for 5 minutes of recording).
- **High Capital & Consumable Cost:** the platform and the accessories, namely the HD-MEA microchip plates, are expensive compared to conventional low density benchtop electrophysiology tools.
- **Simultaneous Recording Limitations:** although each well features a dense grid of 26,400 physical microelectrodes, the chip contains only 1,020 readout channels that can record simultaneously. To determine which electrodes connect to these 1,020 channels, the system runs an automated “activity scan”— lasting a predefined time per configuration, and briefly measuring blocks or rows of electrodes across the surface to identify where signal spikes occur. However, selection code is not open source, the targeted areas might be not accurate nor representative of the biological sample due to:
  ▪ Temporal Blind Spots: Neurons fire asynchronously. If a cell or network connection remains quiet during the predefined time of the activity scan, those electrodes are marked as inactive and excluded from the main recording session.
  ▪ Selection Bias: The auto-selection algorithm inherently favors large, rapidly firing somas with high signal amplitudes, consistently ignoring low-amplitude axonal signals, sub-threshold events, or slow-firing subpopulations.
  ▪ Static Mapping of Dynamic Networks: Once the configuration of 1,020 electrodes is locked in, it remains fixed for the experiment. If neural activity shifts spatially—such as during a drug response, synaptic plasticity event, or functional network reorganization—the preset electrodes miss where the active signals have migrated.

### Key resources table

| REAGENT or RESOURCE | SOURCE | IDENTIFIER |
|---|---|---|
| Chemicals, peptides, and recombinant proteins |  |  |
| Tergazyme(R) enzyme detergent | Sigma Aldrich | Z742918 |
| Experimental models: Cell lines |  |  |
| Human iPSCs | Reinhardt et al. 2013 | T12.9 |
| Human iPSCs | ALSTEM | iPS15 |
| Human iPSCs | Reinhardt et al. 2013 | IM2 |
| Human iPSCs | EBISC | EDi001-A |
| Human iPSCs | Coriell | GM25256 |
| Software and algorithms |  |  |
| Maxwell Scope software | Maxwell Biosystems |  |
| Other |  |  |
| Brainphys (with its own supplement, SM1) | Stemcell Technologies | #05792 |
| B27 + VITA | Thermo Fisher | 17504044 |
| B27 - VITA | Thermo Fisher | 12587010 |
| N2 | Thermo Fisher | 17502001 |
| GDNF | PeproTech | 450-02-250UG |
| BDNF | PeproTech | 450-10-250UG |
| C-AMP | Biosynth | ND07996 |
| Glutamax | Thermo Fisher | 35050061 |
| MEM-NEAA | Thermo Fisher | 11140050 |
| KO DMEM | Life Technologies | 10829018 |
| Stemflex Medium | Thermo Fisher | A3349401 |
| Matrigel | Thermo Fisher | 11553620 |
| Revitacell (RC) | Thermo Fisher | 15317447 |
| HyClone FBS | Thermo Fisher | SH300070.01 |
| Geltrex | Thermo Fisher | A4000046803 |
| DMEM-F12 | Thermo Fisher | 21331046 |
| Essential 8 | Life Technologies | A1517001 |
| IWR-1-endo Wnt inhibitor | Merck Millipore | 681669 |
| SB431542 | Sigma Aldrich | S4317 |
| Y-27632, Rock Inhibitor | Adooq Bioscience | A11001-50 |
| Insulin Solution Human | Sigma-Aldrich | I9278-5ML |
| Heparin solution | Stemcell Technologies | #07980 |

## Materials and equipment

### Media

#### hESC medium (50mL)

| **Reagent** | **Initial concentration** | **Final concentration** | **Volume** |
|---|---|---|---|
| DMEM-F12 | - | - | 40mL |
| KOSR | - | 20% v/v | 10mL |
| FBS | - | - | 1.5mL |
| Glutamax | 100x | 1x | 0.5mL |
| NEAA | 100x | 1x | 0.5mL |
| 2-b-mercaptoethanol | 50mM | 0.35uM | 0.35uL |
| Total |  |  | 50ml |

***Note on storage conditions***: 4°C, 4 weeks.

#### Add freshly

| **Reagent** | **Initial concentration** | **Final concentration** | **Volume** |
|---|---|---|---|
| Rock-inhibitor | 10mM | 50uM | 250ul |
| bFGF | 100ug/ml | 4ng/ml | 2ul |

***Note on storage conditions***: Once prepared, store aliquots at -20°C. Follow the manufacturer’s guidelines for maximum storage time.

#### Neural induction medium (50mL)

| **Reagent** | **Initial concentration** | **Final concentration** | **Volume** |
|---|---|---|---|
| DMEM-F12 | - | - | 48,5mL |
| N2 supplement | 100x | 1x | 0.5mL |
| Glutamax | 100x | 1x | 0.5mL |
| NEAA | 100x | 1x | 0.5mL |
| Heparin | 2 mg/ml | 1 ug/ml | 25ul |
| Total |  |  | 50ml |

***Note on storage conditions***: 4°C, 4 weeks.

#### Cerebral organoid differentiation medium – or + Vitamin A (250mL)

| **Reagent** | **Initial concentration** | **Final concentration** | **Volume** |
|---|---|---|---|
| DMEM-F12 | - | - | 120mL |
| Neurobasal | - | - | 120mL |
| N2 supplement | 100x | 1x | 1.25mL |
| B27 **without Vitamin A or with Vitamin A** | 50x | 1x | 2.5mL |
| Glutamax | 100x | 1x | 2.5mL |
| NEAA | 100x | 1x | 1.25mL |
| Insulin | - | - | 62.5uL |
| P/S | 100x | 1x | 2.5mL |
| 2-b-mercaptoethanol | - | - | 87.5uL of 1:100uL solution on DMEM-F12 |
| Total |  |  | 250ml |

***Note on storage conditions***: 4°C, 4 weeks.

#### Recording medium for cerebral organoids

| **Reagent** | **Initial concentration** | **Final concentration** | **Volume** |
|---|---|---|---|
| Brainphys (with his own supplement) | - | - | 46,3ml |
| B27 + VITA | 50x | 1x | 1000ul |
| N2 | 100x | 1x | 500ul |
| GDNF | 10ng/ul | 20ng/ml | 100ul |
| BDNF | 10ng/ul | 20ng/ml | 100ul |
| C-AMP | 100mM | 500ug/ml | 510ul |
| Glutamax | 100x | 1x | 500ul |
| NEAA | 100x | 1x | 500ul |
| Total |  |  | 50ml |

***Note on storage conditions***: 4°C, 4 weeks.

#### Cortical organoid medium growth

| **Reagent** | **Initial concentration** | **Final concentration** | **Volume** |
|---|---|---|---|
| Brainphys (with his own supplement) | - | - | 46,3ml |
| B27 - VITA | 50x | 1x | 500µl |
| N2 | 100x | 1x | 500µl |
| P/S | 10ng/ul | 20ng/ml | 500µl |
| Chemically defined lipid concentrate | 10ng/ul | 20ng/ml | 500µl |
| Glutamax | 100x | 1x | 500µl |
| NEAA | 100x | 1x | 500µl |
| Total |  |  | 50ml |

***Note on storage conditions***: 4°C, 4 weeks.

#### Cortical organoid differentiation medium 1 (CDMI)

| **Reagent** | **Initial concentration** | **Final concentration** | **Volume** |
|---|---|---|---|
| G-MEM | - | - | 38.5ml |
| KOSR | 100% | 20% | 10µl |
| MEM-NEAA | 100x | 1x | 500µl |
| Sodium Pyruvate | 100mM | 1mM | 500µl |
| 2-mercaptoethanol | 100mM | 1mM | 500µl |
| Pen/Strep | 100x | 1x | 500µl |
| Total |  |  | 50mL |

#### Cortical organoid differentiation medium 2 (CDMII)

| **Reagent** | **Initial concentration** | **Final concentration** | **Volume** |
|---|---|---|---|
| DMEM-F12 | - | - | 96ml |
| GlutaMAX | 100x | 1x | 1ml |
| N-2 Supplement | 100x | 1x | 1ml |
| Chemically defined lipid concentrate | 10ng/ul | 20ng/ml | 1ml |
| Pen/Strep | 10ng/ul | 20ng/ml | 1ml |
| Total |  |  | 100ml |

#### Cortical organoid differentiation medium 3 (CDMIII)

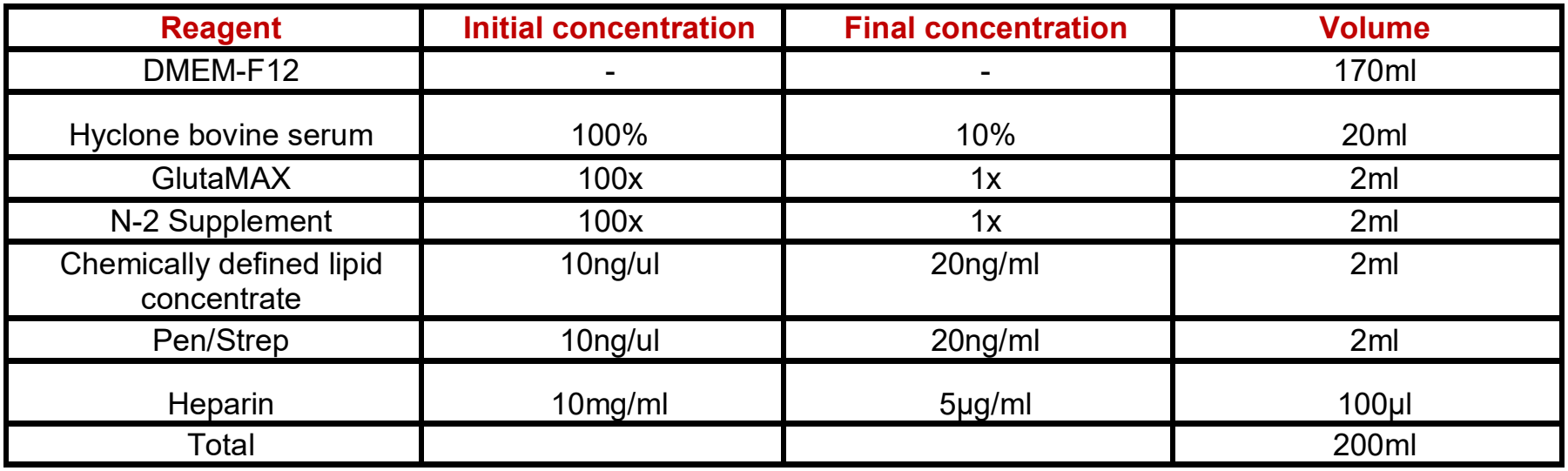

| **Reagent** | **Initial concentration** | **Final concentration** | **Volume** |
|---|---|---|---|
| DMEM-F12 | - | - | 170ml |
| Hyclone bovine serum | 100% | 10% | 20ml |
| GlutaMAX | 100x | 1x | 2ml |
| N-2 Supplement | 100x | 1x | 2ml |
| Chemically defined lipid concentrate | 10ng/ul | 20ng/ml | 2ml |
| Pen/Strep | 10ng/ul | 20ng/ml | 2ml |
| Heparin | 10mg/ml | 5µg/ml | 100µl |
| Total |  |  | 200ml |

#### Cortical organoid differentiation medium 4 (CDMIV)

| **Reagent** | **Initial concentration** | **Final concentration** | **Volume** |
|---|---|---|---|
| DMEM-F12 | - | - | 166ml |
| Hyclone bovine serum | 100% | 10% | 20ml |
| GlutaMAX | 100x | 1x | 2ml |
| N-2 Supplement | 100x | 1x | 2ml |
| Chemically defined lipid concentrate | 10ng/ul | 20ng/ml | 2ml |
| Pen/Strep | 10ng/ul | 20ng/ml | 2ml |
| Heparin | 10mg/ml | 5µg/ml | 100µl |
| B-27 Supplement | 50x | 1x | 4ml |
| Total |  |  | 200ml |

## Step-by-step method details

### iPSC culturing

#### Timing: 1 week

1. Plate coating:
  a. Geltrex coating:
    i. Thaw a vial of Geltrex keeping it O/N at 4°C immersed in ice. Geltrex can be aliquoted in smaller quantities and frozen at −80°C. Follow the manufacturer’s instructions for this step.
    ii. Resuspend an aliquot of Geltrex in cold KO DMEM diluting it 1:100.
      - First add 1mL of KO DMEM in an Eppendorf containing Geltrex.
      - Transfer everything to falcon tube with remaining KO DMEM.
      - Resuspend carefully and do not let the Geltrex solution stand for long, otherwise the Geltrex solidifies.
    iii. Coat wells of a 6-well plate by depositing 1.5mL of solution per well.
    iv. Incubate at 37°C for 60min or O/N at room temperature (RT). After this time, coated plates can be stored at 4°C until use. Note. Consider checking the state of the coating before plating any cells. Do not store coated plates for longer than 1 month.
  b. Thawing:
    i. Pre-warm suitable medium for iPSC culture (Stemflex medium or Essential 8) and Rock inhibitor (Revitacell or Y-27632). Prepare a solution containing the right amount of Rock inhibitor in your preferred iPSC culture medium. Revitacell is diluted 1:100, whilst Y-27632 is diluted to a 10µM final concentration. Prepare the solution considering 2mL per well. Note. Consider the recommendations of the manufacturer of your preferred iPSC medium choice regarding the frequency of media refreshment.
    ii. Thaw cells in a lukewarm water bath by whisking the tube until a small clump of ice remains.
    iii. Resuspend cells in 5mL of medium and spin down for 3min at 300xg.
    iv. Remove the medium and resuspend cell pellet in iPSC medium containing Rock inhibitor.
    v. Remove Geltrex coating from the plate and plate the cells.
    vi. Incubate at 37°C O/N.
    vii. After 24h, Rock inhibitor should be removed.
2. Growing:
  a. Weekdays: refresh cells with 2mL Stemflex every 2 days. Note. For cells grown on Essential 8, medium should be refreshed daily.
  b. Weekends: refresh cells on Friday with double the amount of Stemflex. Note. For cells grown on Essential 8, consider more stable options for weekend culture, such as Essential 8 Flex.
3. Splitting:
  a. When cells are 70-80% confluent, they are ready to be split.
    i. Prepare a pre-coated well plate with Geltrex. Note. If the plate had been stored at 4°C, bring to RT or place it for 60min at 37°C.
    ii. Pre-warm iPSC medium with Rock inhibitor.
    iii. Remove medium from cells.
    iv. Wash once with 1mL 1x PBS.
    v. Add Accutase (0.75mL / well) and incubate for 3-5min at 37°C until cells detach.
    vi. Resuspend cells in 5mL iPSC medium and centrifuge for 3min at 300xg.
    vii. Resuspend cells in appropriate volume of iPSC medium plus Rock inhibitor.
    viii. Remove Geltrex solution from the wells.
    ix. Add 1/10 - 1/40 of the cell suspension to the new wells. Make sure the final volume of iPSC medium plus Rock inhibitor is 2mL per well.
    x. Incubate at 37°C O/N.
    xi. Refresh cells with Stemflex (**w/o Rock inhibitor**) the next day.
4. Freezing:
  a. When cells are 70-80% confluent, they are ready to be frozen. Note: Depending on the cell number on the well, cells can be frozen more or less confluent.
    i. If you use iso-propanol freezing boxes, place them in the fridge for 30min before starting.
    ii. Prepare freezing medium:
      - Make a mixture of 60% KOSR + 20% iPSC medium + 10% DMSO.
      - Mix until DMSO is completely dissolved.
    iii. Remove medium from the cells and wash with PBS.
    iv. Add Accutase and incubate for 3-5min at 37°C.
    v. Resuspend pellet in 5mL iPSC medium and centrifuge 3min at 300xg.
    vi. Label freezing vials.
    vii. Remove supernatant and resuspend cells in 1mL of freezing medium.
    viii. Add 1mL of cell suspension per vial.
    ix. Put the vial in the cold iso-propanol box.
    x. Place in −80°C freezer O/N.
    xi. Place the vials as soon as possible in a liquid N2 tank or equivalent freezer.

### Cerebral organoid generation

#### Timing: 2 weeks

1. Culture iPSCs like described before to a confluency of 80%.
2. **<u>Day 1:</u>** Detach cells using the splitting procedure described before.
3. After pelleting down the cells, resuspend the cells in 1mL of iPSC medium.
4. Count the cells and take the volume corresponding to 900 000 cells. Place it on a new 15mL falcon and centrifuge for 3min at 300xg.
5. Resuspend the pellet in 15mL of supplemented hESC medium with Rock inhibitor and bFGF (4ng/µL). ***<u>Note:</u>*** These calculations are calculated to have 9000 cells per well of a 96-well plate.
6. Mix gently and fill the 15mL cell suspension into a reservoir.
7. Transfer 150μL cell suspension per well into a 96 ultra-low adhesion plate.
8. **<u>Days 3-5:</u>** Change medium (50% of the total volume) every second day until day 5, when Rock inhibitor and bFGF are removed from the culture. ***<u>Note:</u>*** Observe the embryoid bodies (EBs) under the microscope. They should form single colonies within the first 24-48 hours with only little cell debris around.
9. **<u>Day 6:</u>** Change to neural induction medium. Remove as much medium as possible on the first exchange. ***<u>Note:</u>*** Following the Lancaster protocol, EBs should start brightening at the edges with the introduction of this medium. They may form protrusions.
10. Refresh medium every other day until **<u>day 11</u>**.
11. **<u>Day 11</u>**: Change to Cerebral organoid differentiation medium without Vitamin A to induce differentiation. Exchange it each second day until **<u>day 15</u>**.
12. **<u>Day 15</u>**: Change to Cerebral organoid differentiation medium containing Vitamin A.
13. From here on, medium can be replaced twice a week until organoids are ready for plating onto the MEA plates. ***<u>Note:</u>*** Continue to observe the organoids under the microscope. Since the whole-brain organoid protocol is a differentiation by default, not every organoid will differentiate in the same way. Some organoids may experience failed differentiation.

### Cortical organoid generation

#### Timing: 40-150 days

1. Follow the steps for iPSC culturing and organoid generation as described above for the generation of whole-brain organoids until step 7.
2. **<u>Day 1-6</u>**: Replace 80µL of the medium every two days with cortical differentiation medium 1 (CDMI).
  a. Prepare 12mL of CDMI with 1.2µL IWR1, 6µL SB431542 and 24µL Rock inhibitor.
3. **<u>Day 6-18</u>**: Exchange 80µL of the medium every two days with CDMI.
  a. Prepare 12mL of CDMI with 1.2µL IWR1 and 6µL SB431542.
4. **<u>Day 18-35</u>**: Transfer organoids to a 24wp with 500µL cortical differentiation medium 2 (CDMII) on a shaker (70rpm) and make a full medium replacement every week. For the transfer, use a cut P1000 tip to aspirate the organoid without harming it.
5. **<u>Day 35-70</u>**: Transfer the organoids into a petri dish (20 approximately per dish) with 20mL of cortical differentiation medium 3 (CDMIII) on a shaker (70rpm) and exchange medium every week.
6. **<u>Day 70-onward</u>**: Replace medium by cortical differentiation medium 4 (CDMIV) and keep the organoids in the same conditions until they are ready to be plated on the MEA plates.

### Organoid plating on HD-MEA plates

#### Timing: 2 days

1. **<u>Day-2</u>**: Surface Sterilization and Pre-conditioning (**<u>required for Maxwell 6-well plates</u>**). ***<u>Note</u>***: The 24-well plates are commercialized in sterile conditions.
  a. Prepare a 1% Terg-a-zyme solution (10 g/L) in deionized water. ***<u>Note:</u>*** always use fresh 1% Terg-a-zyme solution.
  b. Add 1mL of 1% Terg-a-zyme solution to each well of the plate and incubate at RT for 2 hours.
  c. Remove the 1% Terg-a-zyme solution and wash the plate three times with deionized water. Ensure that the 1% Terg-a-zyme solution is completely washed out.
  d. Add 1mL of 70% ethanol and incubate under the biosafety cabinet for 30min.
  e. Wash three times with sterile deionized water.
  f. Proceed to first coating. ***<u>Note:</u>*** These steps are crucial for the hydrophilicity of plate surface.
2. Coating (**<u>day −2 to −1</u>**):
  a. **<u>Day −2</u>**: Prepare a 0.1 mg/mL Poly-D-Lysine (PDL) solution in ice-cold 1xPBS. Deposit 500µL of PDL-coating solution per well and incubate O/N at 37°C.
  b. **<u>Day −1</u>**: Aspirate the PDL solution from the wells (avoid touching the electrode surface) and wash the wells once with 500µL of 1xPBS. Prepare a solution of 0.01 mg/mL Laminin dissolved in ice-cold 1xPBS and add 500µL in every well. Incubate for 1 hour at 37°C. Proceed to plating the organoids on the plates. ***<u>Note</u>***: Plates can be incubated with Laminin overnight as well. Avoid allowing the coating solution to dry, as PBS evaporation may result in salt precipitation on the electrode surface and affect the quality of the coating.
3. Organoid plating on MEA plates (**<u>day 0</u>**):
  a. ***<u>Notes and Material needed:</u>***
    i. If possible, work under an open hood for better visibility. Avoid tilting the plate.
    ii. Thaw a small aliquot of Matrigel/Geltrex on ice.
    iii. Use the 200µL pipet with 200µL cut tips for transferring the organoids from the 96-well plate to the electrode surface. Use a 10µL pipet with 10µL tips for removal of additional medium and finer manipulation of the organoid. Do not touch the electrodes. ***<u>Note:</u>*** To place the organoid in the center of the electrode surface, a fine brush can also be used. However, it should be compatible with sterilizing methods (e.g., autoclaving, ethanol, etc.).
    iv. Depending on the differentiation time of the cultures at the day of seeding, you might choose to generate bigger organoids for easier manipulation.
    v. Earlier seeding (15-days of differentiation) increases the chances of covering most electrodes with neurites than late/mature seedings (30-days of differentiation onwards). However, for longitudinal studies, seeding the organoids too early may result in low activity until the organoids are more mature and it can increase the probability of detachment from the plate.
    vi. If seeding the whole plate, do not seed all organoids at once. It is advised to do small batches (2 rows) to avoid the first seeded organoids drying out. Maxwell recommends using Breathe-Easy® sealing membranes to cover the wells during the process to prevent evaporation in the rest of the wells that are not being manipulated at the same time.
  b. **Procedure**:
    i. Grab a single organoid from the 96-well plate with a 200µL cut pipette tip.
    ii. Let the organoid sink in the medium in the pipette tip and carefully place the organoid on top of the electrodes without touching them.
    iii. If done properly, the organoid should remain in the center with little medium. If there is too much of it, the organoid will most likely move to the borders of the well. You can aspirate the rest of the liquid around the organoid very carefully with a 10uL tip. Additionally, you can use sterile Sugi spears (pointed tip) to absorb the medium around the organoid. Do not get too close to the organoid or you will absorb it as well. Sugi spears can touch the electrodes without damaging them.
    iv. Place the organoid for 5min at 37°C in the incubator to dry the organoids (max. 10min for bigger organoids). After this, put a droplet of Matrigel/Geltrex over each organoid already seeded. Allow the Matrigel/Geltrex to get viscous before putting the droplet by keeping it for a few seconds in the tip of the pipet at room temperature before adding it over the organoid. If the Matrigel/Geltrex is too liquid, this will most likely move the organoid out of the center. If the Matrigel/Geltrex is sticky, the droplet will remain on top of the organoid and in the center.
    v. Once the organoids are covered, place the plate at 37°C for 15min. This time is enough for the Matrigel/Geltrex to polymerize and fix the organoid in place.
    vi. Carefully add 150µL medium to the 24-wells (add more volume in the case of the 6-well plates) without detaching the organoids and cover the wells with Breathe-Easy® sealing membranes to prevent evaporation.
    vii. Add additional 850µL of medium to the wells without detaching the organoids the day after seeding. ***<u>Note</u>***: Besides using Breathe-Easy® sealing membranes, adding sterile water to the space between the wells can also prevent evaporation.
    viii. The organoids need to settle for at least 24h after plating them on the MEA plate. The recovery period can go up to one week to allow the organoids to spread out neurites on the electrode surface. Media changes and manipulations reduce activity. Hence, it is recommended to avoid changing the medium of the organoids right before a measurement. Figure 1 shows cerebral organoids plated on the electrode surface of Maxwell 24-well plates.
    ix. ***<u>Note</u>***: The variability of the assay is quite high, meaning that not all the organoids plated on the MEA plates will show activity. Therefore, consider using at least 20 organoids per condition.
4. Cleaning of the plates and reusability (**<u>at the end of the experiment</u>**):
  a. ***<u>Notes and Material needed:</u>***
    i. MEA plates can be reused as long as the electrode surface is not damaged. To use the plates for different experiments, the organoids must be removed first, so that no biological material remains on the electrode surface. Then, the plates need to be sterilized and freshly coated again.
    ii. Plate reuse might lead to contamination. Therefore, manufacturer’s guidelines typically do not recommend reusing these plates. In our experience, reusing the plates once did not increase the risk of contamination in the wells. We do recommend to check for noise in the electrodes with an activity scan before plating.
  b. **Procedure**:
    i. Fill the MaxTwo wells with Trypsin-EDTA (0.25%) to remove cell debris and place the plate in the incubator at 37°C. Incubate for 30 mins.
    ii. Pipette up and down to detach the organoid from the electrode system. Then discard the dissociation solution and rinse the wells three times with deionized water.
    iii. Gently wash the plate with 70% ethanol and rinse it three times with deionized water.
    iv. If you are using the plate directly, proceed with the sterilization and coating steps. If not, store the plate dry and protected from light, as well as dust, at room temperature. ***<u>Note:</u>*** *Work* under the biosafety cabinet so that the sterility of the plate is preserved.

**Figure 1:**
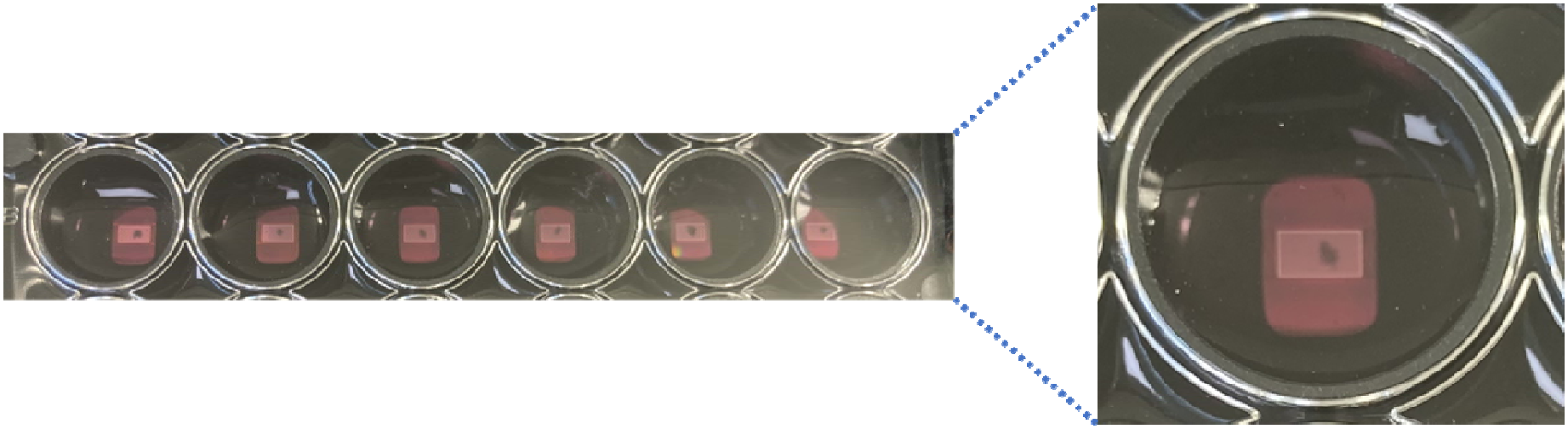
Whole-brain organoids plated on a Maxwell HD-MEA 24-well plate.

### Recording of Brain Organoids plated on HD-MEAs

#### Timing: 2 days

Normal maintenance of the organoid cultures on the MEA plates is achieved by slowly aspirating the old medium and replacing it with fresh medium twice a week. Recordings can be done in the organoids’ own differentiation medium. However, ***BrainPhys™ Neuronal Medium*** is advised as a serum-free basal medium that is optimized to yield a higher proportion of electrophysiologically active neurons by mimicking the central nervous system (CNS) extracellular environment. The general recommendation is to keep the organoids in this medium for long-term culturing and measurements. However, whereas the organoid medium is hyperglycemic, BrainPhys medium has less glucose, which can impact the culture. Therefore, some publications suggest supplementing BrainPhys for long-term culture [9]. Some other protocols recommend mixing the maintenance medium of the organoids with BrainPhys, until exchanging it for BrainPhys completely [10]. Here, recordings on cerebral organoids were performed in supplemented BrainPhys only and all-in-one-time added 24h before every measurement. The medium was switched back to Cerebral organoid Differentiation medium + Vitamin A after each recording to avoid potential metabolic stress caused by a prolonged exposure to the low-glucose Brainphys medium [11]. In the case of the cortical organoids, they were acclimated by gradually exchanging their own medium for BrainPhys from day 40 of culture and then were kept exclusively on BrainPhys. For this exchange CDMIII medium was supplemented with 25% brainphys, for the next medium change 50% and then 75% and 100% in the next changes (biweekly changes, day 43, 46, 48, 51 respectively). Brainphys was supplemented with SM1 as described by the manufacturer and N2, B27 and heparin in relative quantities equal to CDMIII and CDMIV. A systematic signal comparison between the two types of maintenance media was not performed.

1. **<u>Day −1</u>**: 24h before recording do a complete media change to BrainPhys medium – better if this corresponds to one of the scheduled exchange days, to minimize organoid stress
2. **<u>Day 0</u>**: Every measurement day
  i. Turn on the computer, the CO2 controller system. Ensure that the CO2 is flowing in the controller, and the MaxTwo Multiwell system. The MaxTwo system itself has only one button to command it. To start it, gently put your finger on the button and leave it pressed until the blue light blinks. You can also use this button to open and close the system’s door and to lock and unlock the plates. To open the door of the system, tap the button once. You do not need to press the button, just tap it. To release or lock the plate, tap the button twice. Once the system is up and running, you will also be able to command it via the interface (see next steps).
  ii. After inserting the plate, click on ***Initialize*** on the lower left corner and, if not already present, insert the code associated with the plate. Do this every time you are inserting the plate. Then click on ***Offset***, to adjust the offsets of the system. Click on it every time you insert the plate.
  iii. Each well has 26000 electrodes, but the system is capable of recording from 1024 electrodes at a time per each well. For this reason, in the MaxLive software, select ***Activity Scan*** on the Assays tab to automatically identify the more active electrodes before each recording, in order to record from the 1024 more active ones. within the MaxLive software.

##### For performing the Activity Scan

1. Select the configuration to use. We observe that ***Sparse 7x coverage*** is a good trade-off between the selection accuracy and the time spent for the scan. Indeed, with this selection method, the majority of the electrodes are tested (and evaluated with the aim of establishing if they can be included or not in the actual recording session), and the actual scan lasts about 20 minutes. Due to the density of the electrodes, we see no big differences between the full scan (which would require more time but consider more electrodes for the selection) and the Sparse 7x coverage.
2. Set the ***time per configuration***, which is the amount of time the scan spends in each configuration (the configuration Sparse 7x, indeed, splits the well in 7 regions to analyze one region at a time – one configuration at a time – trying to find the most active electrodes in each region, or configuration). Adjusting the time per configuration is useful if you expect long periods of inactivity in the sample. If parameters are adjusted, we highly recommend keeping these adjustments throughout measurements so that it is possible to compare measurements.
3. Select the option *‘****Record only spikes’***. *In this preliminary assay, it is nor recommended to record all the row data, since the main thing that matters here is to select the most active electrodes (an electrode is defined active depending on how many* ***spikes per unit of time*** *it records). Thus, you can store only the information about the spikes, the data recorded will less massive*.

Additionally, the parameters for the ***Activity Scan*** optimized are :

- **Firing Rate threshold**: 0,1 Hz
- **Spike amplitude threshold**: 20 uV
- **ISI threshold**: 100 ms

All the other parameters that you can tune are visualization options. Click on ***Run Analysis*** to perform the analysis. After the activity scan, you will get the visualization of the results in terms of activity recorded on each electrode of the well (with several associated metrics), and the option to analyze them right away. In this case, click on *‘****Continue to analysis****’* and the software will direct you to analysis.

Clicking on ***Open Results Folder or Export Metrics*** you can visualize the results in their folder (images and graphs produced reporting some of the metrics recorded *– especially the percentage and distribution of active electrodes, the firing rate, the spikes amplitude and the inter-spike-intervals recorded per each electrode*) or export the metrics (excels or csv files with all the metrics cited above or summary metrics, you can choose).

Once the activity scan is completed, the **Network selection** can be performed to record the continuous signals of the selected electrodes that have the highest activity during the activity scan. In the MaxLive software select ***Assays*** → ***Network Assay***

Click on ***‘Use Activity Scan’*** to upload the Scan performed before in the Network assay, so that only the signals coming from <u>the electrodes identified as active in the Activity Scan</u> will be collected.

It will show you all the activity scan performed <u>for that exact plate</u>, reporting the number of the plate, at the activity scan performed for each plate. Select the **one you want** to base your Network Assay on. Select the **selection method**. For this application, if you have a lot of signal is better to use ***‘Feature maximization*’** as option while setting the Network assay. In this manner the software will record from the more active electrodes identified with the activity scan, for a total of 1024 electrodes. While if you don’t have a lot of signal is better to use ***‘Hot spots’***. Choose “amplitude” to select the hotspots. In this step we recommend 20 hotspots, as in this manner, the software will select the 20 regions including the electrodes that show the highest amplitude and will record from those + surrounding electrodes (forming 20 recording spots, always for up to a total number of 1024 electrodes recorded – but generally less) (usually between 900 and 1024). The downside to feature maximization is that the collected data is bigger in size, however the possibility of detecting the construct activity with high precision is higher (with Hot spots configuration, some inactive electrodes may be included in the analysis). On the other side, recording from spots of electrodes may be useful for LFP detection and signal processing analyses that can be conducted downstream. Click on ***‘Finish’***.

*Doing this, the system will know which electrode configuration it has to upload, but the actual uploading will be done once the record is started (****and it can require between 1 and 2 minutes****). If time is important in your experiment and you don’t want to lose time at the beginning of the recording (for instance you want to measure the effect of a drug at a certain time) click on ‘****Evaluate selection****’ and then click on ‘****Route selected****’ and finally on ‘****Finish****’. In this way it will upload the configuration before the actual start of the recording*.

Choose your ***‘Record time’*** in seconds and **<u>deselect ‘*Record only spikes*’</u>**. In this way all the raw data will be recorded. Click on ***‘Run assay’*** and perform the Network Assay.

Once the assay is finished, you will get the visualization of the results as for the activity scan, with the raster plot and smoothed activity map for all electrodes per well for a time window of 60s, and the option to analyze them right away. In this case, click on the ***Analysis*** tab and the software will direct you to analyses.

After the Network Assay you can do 3 kind of analyses: you can do an ***Activity Analysis*** (with the same parameters shown before), a ***FR Burst Detector*** (not optimized here) or a ***ISI-N Burst Detector***. The only parameter to set here is the **Minimum number of spikes per Network Burst** and is optimized to **<u>300</u>**. All visualization options can be changed, they will not impact on the analysis. Also in this case, it will be possible ***to Open Results folder or Export Metrics***. *Be careful because each analysis has its own metrics and result folder. Result Folders are organized per plate, per assay on that plate and per well*.

**After the period of recordings on the same plate, detach organoids and clean the plate as described before**.

### Expected outcomes

This paper presents two optimized protocols for two *in vitro* brain organoid models seeded on HD-MEA systems for their recording. Additionally, it proposes a standardized method to record the electrophysiological activity with the MaxTwo HD-MEA system for the extraction of the most widely used functional metrics with an easy-to-perform and reliable procedure implemented in the MaxLive software.

Cerebral and cortical brain organoids must exhibit **maturation markers** before and at the time of recording. In particular, cerebral organoids need to express MAP2 (mature neuron marker) and GFAP (mature astrocytes marker), given the fundamental role of both those cell types in the production of electrophysiological activity^5^. Cortical organoids are selected based on the appearance of smooth periphery and internal rosette-like structures. Staining should be positive for TUJ1, PAX6, CTIP2, SOX2, Nestin and MAP2 at day 35 to show both mature neurons and progenitor cells. Based on our measurements, in cortical organoids most electrical activity occurs between day 50 and 70 of culture. In the case of cerebral organoids, spontaneous activity starts after 2 months of differentiation. Regardless the age of the organoids at their seeding, the plating procedure outlined here ensure stable attachment of the constructs to the chip surface and good viability of the models over long time periods – up to 6 months on the chip.

The procedure of seeding detailed in this work ensure the detection of **spontaneous electrical activity. Figure 2** show representative recordings from both cerebral and cortical 2 months-old seeded on the Maxwell chip. Both the experimental models exhibited a baseline noise level of approximately in amplitude. This is compatible with the values typically reported form the Maxwell Biosystems technology [12]. This noise is stable across electrodes and across chips (data not shown) and does not have systematic components, noise from the MaxTwo’s temperature/CO2 control system, or grounding/shielding issues.

**Figure 2:**
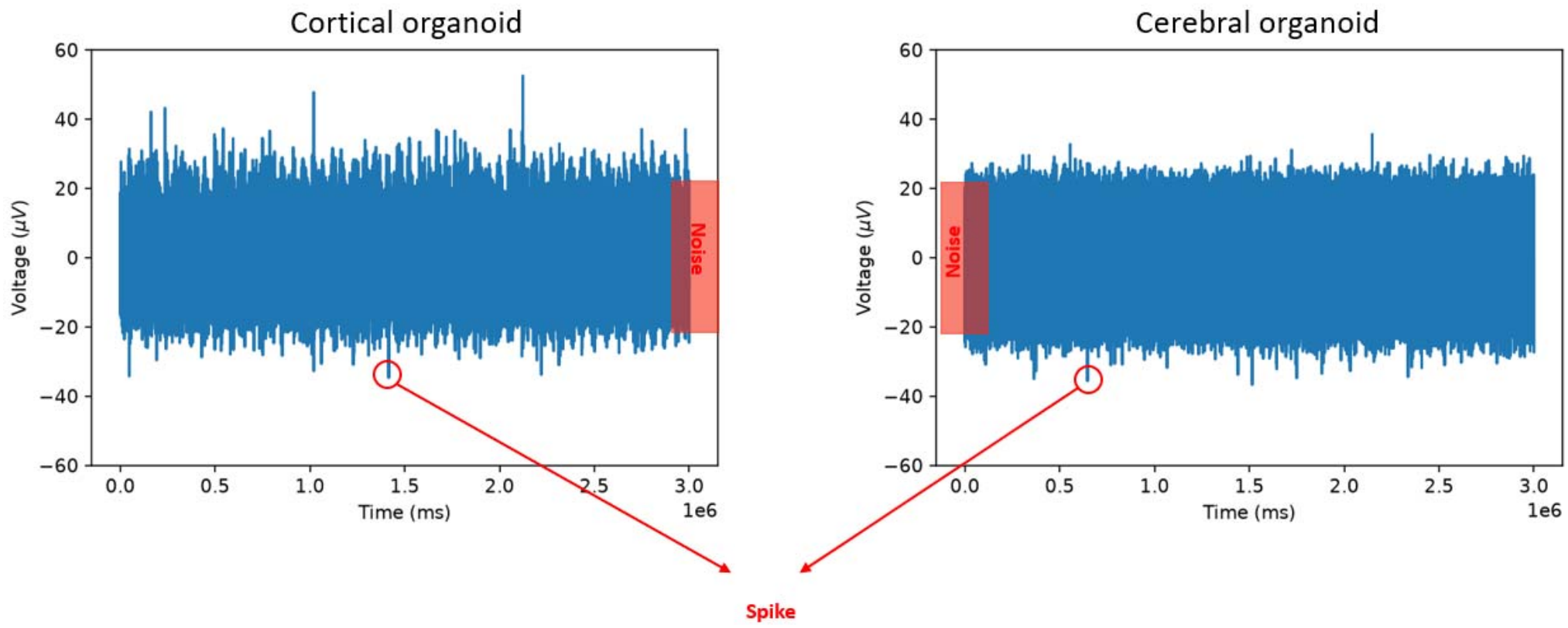
Electrophysiological characterization of brain organoids via HD-MEA.

The amplitude of the noise by visual inspection is a qualitative, quick quality check of the sample to be recorded. For a more quantitative assessment, the Signal-to-Noise (SNR) ratio can be evaluated. This can be useful to evaluate if the spike peaks you are expecting from your sample can be reliably detected. Indeed, Traditional spike detection algorithms identify as spikes the voltage values exceeding a threshold, typically set at 5–7 times the standard deviation (or RMS) of the baseline noise, rather than merely its amplitude[13].

Automated spike detection can be performed using the Maxwell Biosystems software suite, which identifies as active action potentials (i.e., spikes) the signal amplitudes exceeding a pre-defined standard deviation threshold above baseline noise. In both the experimental models, extracellular signals distinct from background noise can be detected and classified as spontaneous spikes. From the spike detection performed, multi-unit and network metrics can be extracted. The registered spike amplitudes centered around, which aligns with published HD-MEA literature for brain organoid preparations. Together, these data confirm that both the organoid models can be effectively recorded using this platform.

Representative 5-minute extracellular voltage traces recorded from cerebral organoids and cortical organoids using the Maxwell HD-MEA platform. Both models display comparable baseline electrophysiological activity with a low system noise amplitude of.

Starting from the recordings collected and the spike detection, quantitative metrics such as the firing rate, the burst dynamics, and the network synchrony can be calculated. **Figure 3** illustrates exemplary representations of typical electrophysiological recordings from both cerebral and cortical organoids, evaluated on the activity scan performed before the network analysis. The organoid exhibits adhesion to the sensor surface, which promotes tight tissue-electrode coupling and reduces signal noise. Spontaneous activity is observed across the culture, with spatial variation in spiking behavior where the most active regions attain a firing rate of approximately 3 Hz. This sustained baseline activity highlights both the functional viability of the neuronal network and the reliability of the bio-interface for long-term monitoring.

**Figure 3:**
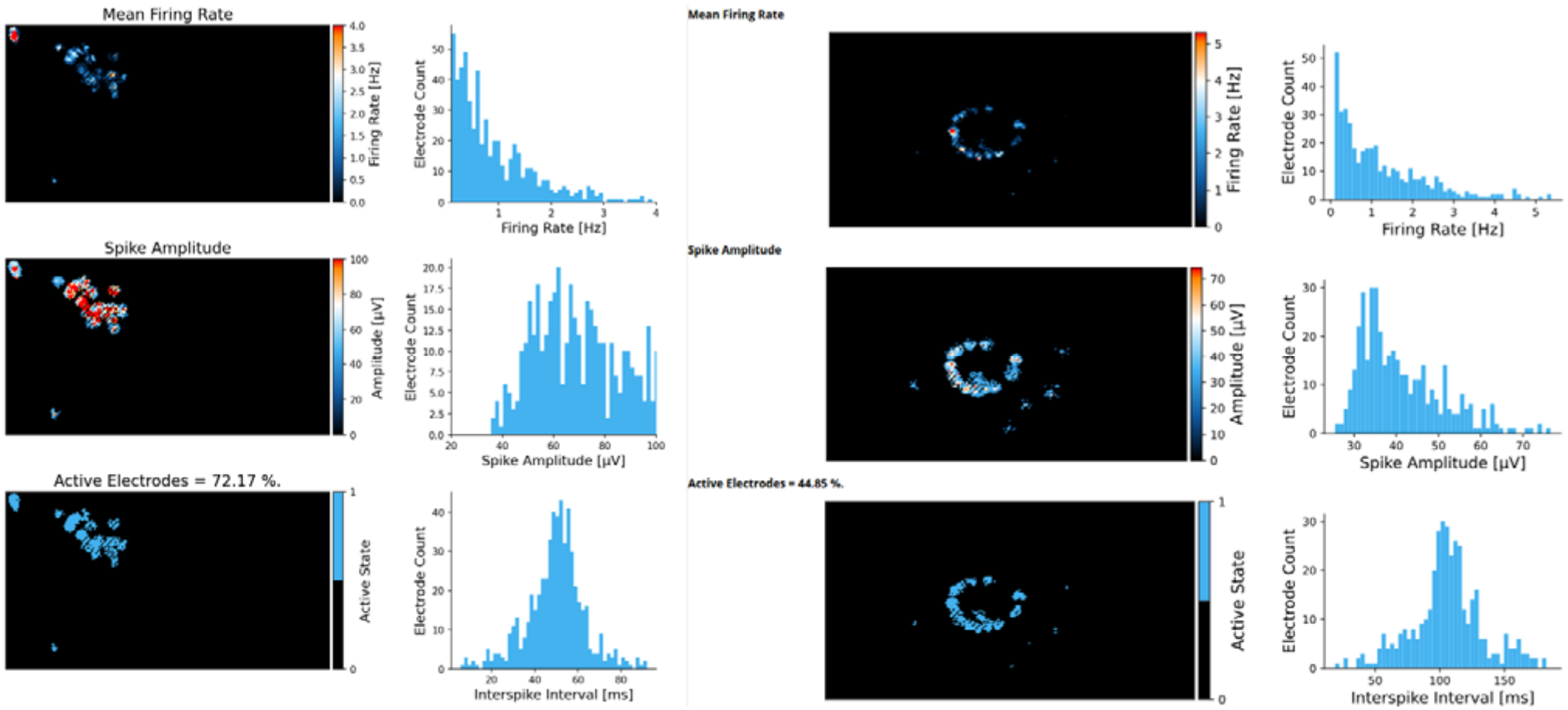
Typical appearance of brain organoids plated on HD-MEA – visualized through MaxLab Live software. Left: cerebral organoid, right: cortical organoid.

### Limitations

Available protocols for generating cerebral organoids produce constructs that exhibit **substantial variability** in microstructure, macrostructure, cellular composition, and maturation trajectories^7^. This variability is intrinsic to the original self-organizing approach[1] as well as to the fact that these are personalized models. However, it represents a fundamental limitation of the system, as it leads to poor reproducibility in functional outputs, particularly in electrophysiological measurements. As a consequence, basic activity parameters such as Mean Firing Rate can vary dramatically, ranging from fractions of a Hertz to hundreds of Hertz, both within a single organoid and across different organoids. This wide dispersion reflects differences in network formation, cellular composition, and maturation state rather than purely technical noise. In addition, organoid growth on microelectrode arrays is highly heterogeneous. Individual organoids differ in their final size, morphology, and growth kinetics, which in turn affects their physical interface with the electrode surface. This leads to variability in the number of active electrodes and influences the electrophysiological parameters obtained from each sample. Moreover, the number of active electrodes can change during subsequent acquisitions, since the organoids might reshape on the MEA chip surface.

A further complication arises from the tendency of cells to **migrate out of the three-dimensional organoid** structure and adhere to the surface of the chip, generating monolayer-like structures surrounding the organoid. This outgrowth can significantly impact electrophysiological recordings, as the detected signals may predominantly originate from this planar cell layer rather than from the organoid itself. Since cells in a monolayer can exhibit different connectivity, maturation, and activity patterns compared to those within the 3D structure, this introduces an additional source of variability and may muddy how the data are interpreted. At the time of post-processing, it becomes challenging to disentangle whether recorded activity reflects intrinsic organoid network dynamics or is biased by the more directly coupled and potentially easier to record monolayer cells. These limitations affect to a more or lesser extent the cortical organoid cultures. Although their patterning and differentiation are more guided, not every organoid reaches proper differentiation. As for the cerebral organoids, when plating them on planar electrodes, it is difficult to understand whether the cortical regions are the ones in contact with the recording electrodes.

Another limitation comes from the properties of **the Maxwell Biosystem recording stage**. Since it can read only 1024 electrodes out of 24600 at a time, the software offers methods for selecting the electrodes with higher activity. Depending on the selection strategy, the subset of electrode recordings may vary between the measurements. In the case presented here, the selection is based on the electrodes with the highest firing rate and a “hotspot” of surrounding electrodes. However, with the hotspots being selected upon a new Activity scan at every recording, their position varied extensively across measurements, depending on the areas of higher activity. This makes comparison between measurements and thus time-series comparisons difficult.

Altogether, these factors contribute to substantial heterogeneity in both structural and electrophysiological readouts, limiting the comparisons across samples and the reproducibility of the subsequent analyses. Moreover, better tools for electrode selection to measure in a more consistent manner would greatly improve functional analyses over time.

### Troubleshooting

#### Problem 1: Cerebral organoids are assuming unconventional shapes and forming vacuoles

Step: Cerebral organoid generation

##### Potential solution

- Be precise in the protocol timings.
- Keep organoids in shaking conditions during and after the differentiation protocol to favor oxygenation of the construct.
- Change medium slowly and carefully remove all the old medium before replacing it to eliminate all debris and cellular waste.

#### Problem 2: Organoids detach from the MEA plate immediately, or after several days from plating

Step: Organoid plating on Maxwell MEA system

##### Potential solution

- To prevent detachment of the organoids, dispense the medium dropwise after plating. Be gentle every time after that.
- Add 50-200 µl after plating (just enough to cover the organoid) to minimize buoyant force. Add the rest of the medium the next day.
- In case of long-term cultures, consider adding some diluted matrix, such as Geltrex or Laminin solution to the culture medium when exchanging it. This will help keep the organoids attached.
- In case of detachment, replace the organoid, put a drop of Geltrex on top of the construct and polymerize in the incubator as previously described.

#### Problem 3: Due to the hotspot selection after activity scan different electrodes are measured every time Step: Recording of Brain Organoids plated on Maxwell MEAs

##### Potential solution

- After several measurements, a pattern of frequently used electrodes arises from the mapping dataset inside the raw data h5 file. By examining an overview of these electrodes, a standard set of electrodes can be defined.
- Finding the overlay of electrodes can also function as a quality control, high variability of the active electrodes often pairs with bad signals.
- A standard set of electrodes does not account for moving or growing cells, hence it can miss important signals.

#### Resource availability

##### Materials availability

This study did not generate any new unique reagents or cell lines.

## Data and code availability

All original and processed data, along with the metadata supporting the findings of this study, are publicly available at: DOI: <u>10.17881/08y4-d648</u>. All scripts used for preprocessing, analysis, and visualization are available at: https://gitlab.com/uniluxembourg/lcsb/developmental-and-cellular-biology/smeele_2026.

## Acknowledgments

*This work was funded by the European Union through the Horizon Europe Programme under the EIC Pathfinder Open project NAP (Grant Agreement No. 101099310); by the Luxembourg National Research Fund Industrial Fellowship 23_BM_18014861_ InhibitPD and the Fondation du Pélican de Mie et Pierre Hippert-Faber. We thank the members of the University of Pisa, Luxembourg and OrganoTherapeutics, which contributed to the project. The authors thank Maxwell Biosystems for their technical assistance and valuable discussions*.

## CRediT Author contributions

**D. Smeele:** Conceptualization, Data curation, Methodology, Validation, Visualization, Writing – original draft, Writing – review & editing. **S. Cerchio:** Conceptualization, Data curation, Methodology, Validation, Visualization, Writing – original draft, Writing – review & editing. **G. G. Giro:** Conceptualization, Data curation, Methodology, Supervision, Validation, Visualization, Writing – original draft, Writing – review & editing. **C. Magliaro**: Conceptualization, Funding acquisition, Resources, Supervision, Validation, Writing – review & editing. **J. C. Schwamborn**: Conceptualization, Funding acquisition, Resources, Supervision, Validation, Writing – review & editing. **S. Cerchio and D. Smeele contributed equally to this manuscript**.

